# CRISPR editing efficiency in RHO-associated retinitis pigmentosa depends on dual-AAV architecture and retinal degeneration

**DOI:** 10.64898/2026.12.18.774786

**Authors:** Hugo Malki, Celine Portal, Anais Clavien, Marion Cornebois, Julie Degardin, Deniz Dalkara, Juliette Pulman

## Abstract

**PURPOSE:** RHO-associated autosomal dominant retinitis pigmentosa (adRP) causes progressive photoreceptor degeneration leading to blindness. CRISPR/Cas9-mediated inactivation of the mutant *RHO* allele is a promising therapeutic approach, but the diversity of *RHO* mutations makes allele-specific editing impractical at scale. Mutation-independent strategies, combining ablation of both alleles with supplementation of a wild-type copy, should circumvent this limitation. Whether such strategies perform equally across models with different degeneration kinetics remains to be established.

**METHODS:** We investigated CRISPR/Cas9 editing delivered by dual adeno-associated virus (AAV) in two mouse models of rhodopsin-linked adRP: a slowly degenerating p.P23H knock-in and a fast-degenerating p.P347S model. Vectors were injected subretinally, and editing was quantified by next-generation sequencing of whole-retina genomic DNA and mRNA. Structure and function were assessed by optical coherence tomography and electroretinography.

**RESULTS:** Retinal degeneration introduced a bias in the quantification of editing, and the size of that bias depended on the degeneration kinetics of the model studied. An optimized dual-AAV system achieved substantial editing in both models, reaching around 40% of rhodopsin transcripts. No structural or functional rescue was observed, and the guide also edited the endogenous mouse *Rho* allele, which was not supplemented.

**CONCLUSIONS:** Efficient mutation-independent *RHO* editing is achievable by dual AAV in both slowly and rapidly degenerating adRP retinas, but the editing efficiency measured on whole-retina DNA is itself shaped by the degeneration state of the tissue, and cannot be interpreted independently of it. The absence of rescue was probably attributable to editing of the unsupplemented endogenous *Rho* allele.

## INTRODUCTION

Retinitis pigmentosa (RP) is a group of inherited retinal dystrophies characterized by the progressive degeneration of photoreceptors, leading to visual impairment and, ultimately, blindness. Among RP cases, 30 to 40% are autosomal dominant (adRP), and the most commonly mutated gene in this form is *RHO*, with more than 150 pathogenic mutations accounting for around 25% of adRP cases ^1,2^. *RHO* encodes rhodopsin, the rod visual pigment, which is essential both for phototransduction and for rod outer segment formation ^3^. Since *RHO* gene mutations act through gain-of-function and/or dominant-negative mechanisms, they lead to the production of mutant rhodopsins that are toxic to rod photoreceptors; these rhodopsins become mislocalized or trapped in the endoplasmic reticulum, causing stress that is followed by apoptosis ^2,4–6^.

Therapeutic approaches for *RHO*-associated adRP consist of two main strategies: mutation-specific approaches that target and knock out only the mutated allele, sparing the healthy allele that ensures the survival and function of photoreceptors; or mutation-independent approaches relying on the deletion of both endogenous alleles, combined with gene replacement using an exogenous healthy *RHO* cDNA. The latter approach has strong translational potential as it circumvents the high mutational heterogeneity of *RHO* and is expected to benefit more patients.

The use of CRISPR/Cas9 in this context of a dominant disorder to achieve this gene suppression is particularly well-suited as it can lead to small insertions and deletions (indels) that ultimately disrupt the gene and the production of toxic mutant rhodopsin ^7^. Several preclinical studies have already validated the potential of CRISPR/Cas9 for *RHO*-associated adRP *in vivo* using mutation-independent “knockout and replacement” approaches ^8–14^.

However, nearly all of these studies pair their own AAV construct with their own adRP model, so two variables change at once. A reported editing efficiency therefore cannot be attributed to the vector or to the model, which makes it impossible to learn from the literature which design choices matter. For example, Wu and colleagues achieved 17% editing efficiency, at the whole neural retina level, in a p.C110R mouse using a dual-AAV system in which Cas9 is encoded in a first vector, while the sgRNA is encoded in a second one ^10^. Dual-AAV delivery has also been reported to improve the editing efficiency of AAV-delivered CRISPR/Cas9 in the retina compared with other vector reconstitution methods ^15,16^. The heterogeneity of the methods used in published studies to quantify gene editing efficiency (percent of indels in the whole neural retina or in the sorted transduced cells, immunohistochemistry, eye fundus, or just functional results such as ERG) further complicates the field’s efforts to establish a threshold for therapeutic efficacy.

In this study, we therefore conducted a two-part comparison: first, between two AAV systems encoding CRISPR/Cas9 to target the *RHO* gene *in vivo*; second, between two mouse models, p.P347S and p.P23H, which implicate distinct mechanisms of rhodopsin toxicity and exhibit different rates of degeneration. Due to the AAV packaging limit (∼4.7 kb) ^17^, delivering the large SpCas9 sequence (∼4.2 kb), its sgRNA, and regulatory elements is challenging. To address this constraint, we used two dual-AAV systems, one adapted from Wu and colleagues ^10^, and another one based on a split-intein method, originally designed as a split adenine base editor by Müller and colleagues, and modified in the present work to obtain a classical Cas9 nuclease ^15^. Co-delivery has been suggested to outperform reconstitution strategies in the retina, but the two have never been tested side by side, which is one reason we compared the architectures directly. Both models carry a mutant human *RHO* sequence (*hRHO*), which we targeted in a mutation-independent manner so that the same guide applies regardless of the underlying mutation. This design allows us to ask two questions in parallel: which features of vector architecture limit editing efficiency in photoreceptors, and whether editing efficiencies measured in models with different degeneration kinetics can meaningfully be compared. We find that the two architectures differ substantially in nuclease expression and in editing efficiency, and that the apparent efficiency depends as much on the cell population in which it is measured (whole retina versus whole photoreceptors) as on the vector used. We also find that the guide, selected against the human sequence, edits the endogenous mouse *Rho* locus, which constrains how functional outcomes can be interpreted in humanized models of this kind.

## RESULTS

### DualAAV-FLCas9 induces editing in p.P23H-RFP and p.P347S mouse models

To evaluate the therapeutic potential of AAV-delivered CRISPR/Cas9 in two mouse models of *RHO*-associated adRP *in vivo*, we used a dual-AAV system adapted from Wu and colleagues ^10^. One AAV encodes the full-length SpCas9 (FLCas9) under the control of a miniaturized version of the CMV promoter (sCMV). The other contains the gRNA targeting *hRHO* under the U6 promoter and a GFP reporter cassette expressed under the ubiquitous CAG promoter as a marker of transduction efficiency (Figure 1A). We refer to this system as “dualAAV-FLCas9”. Animals were injected subretinally at P14 and analyzed three weeks later by fluorescence fundus imaging (p.P23H-RFP mice only), OCT and ERG (Figure 1B).

**Figure 1.**
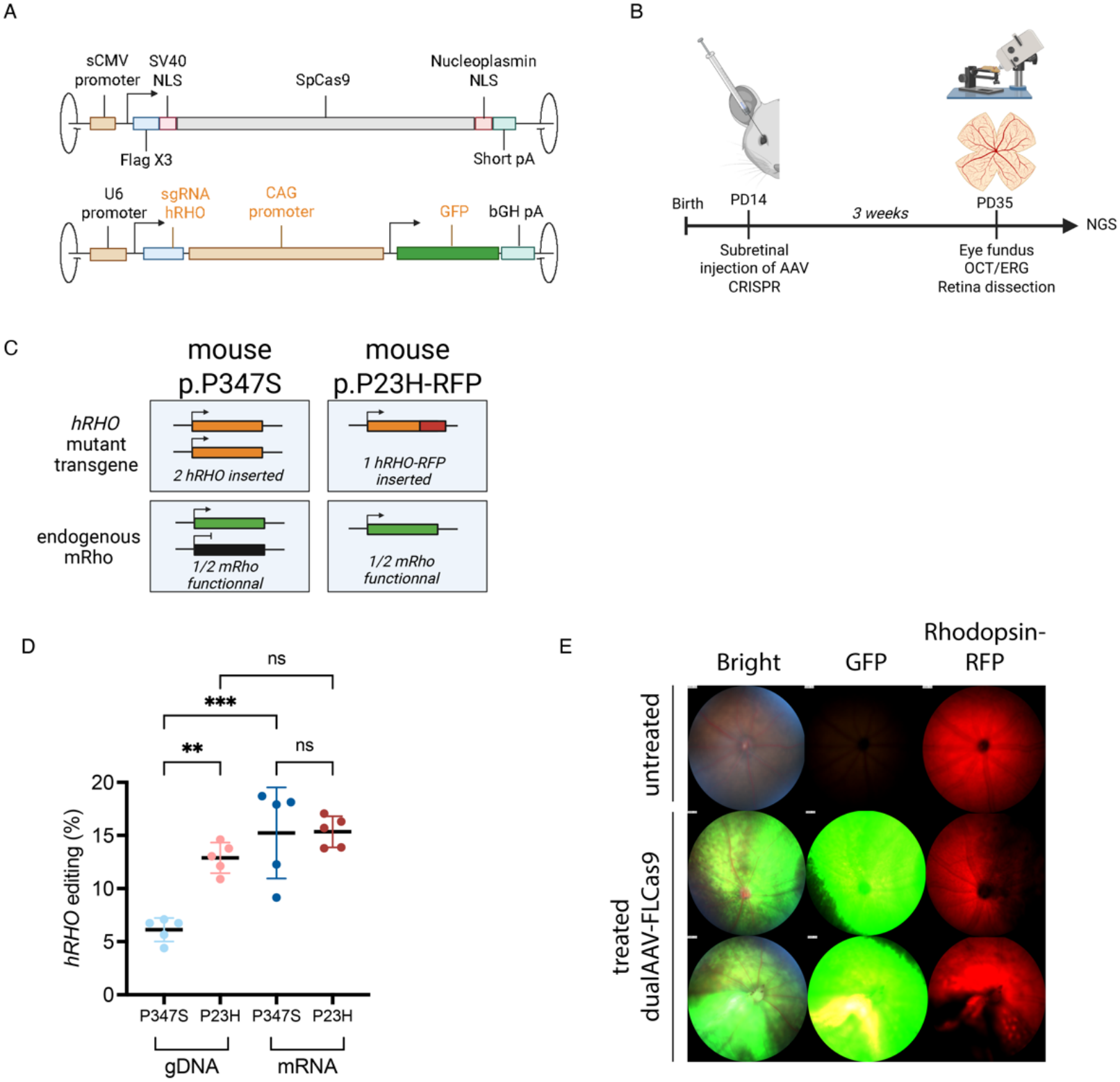
I*n vivo* editing of *hRHO* using 5E10vg of DualAAV-FLCas9. **A.** AAV constructs of the dualAAV-FLCas9. Orange indicates elements modified relative to the construct described by Wu et al. NLS, nuclear localization signal; bGH pA, bovine growth hormone polyadenylation signal. **B**. Timeline of experiments. **C.** Genetic background and copy number for each gene of mouse models used in this study. **D.** Gene editing quantification on *hRHO* transgene in the gDNA or cDNA of the whole neural retina in both models. **E.** Representative fluorescent eye fundus imaging of p.P23H-RFP mouse model. Bright, Brightfield image.

The efficacy of dual AAV-CRISPR was thus assessed in two *RHO*-associated adRP models expressing the mutant *hRHO* transgene with distinct genetic backgrounds: The p.P347S model, which, in a heterozygous state, possesses two copies of the CRISPR-targeted *hRHO* transgene and two copies of the wild-type murine gene *mRho* (one of which is inactivated) that are spared by the sgRNA *hRHO*. The p.P23H-RFP model harbors one wild-type *mRho* copy while the second allele has been replaced by a humanized mutant version of the *hRHO* gene, targeted by the sgRNA *hRHO*, and is fused to an RFP reporter (Figure 1C). In both cases, the *mRho* gene is expected to be spared, thereby avoiding the need for gene replacement as rhodopsin function is maintained and necessary for cell survival.

We quantified gene editing efficiency in the whole neural retina. At 5E9vg, editing reached relatively low efficiency (Supplementary Figure 1A), with no significant difference in *hRHO* transcript levels between dualAAV-FLCas9 and controls (Supplementary Figure 1B and C) and with no improvement in ONL thickness (Supplementary Figure 1D, E, F). We then increased the dose to 5E10vg total and, at the gDNA level, we observed 6% indels rate in the p.P347S mouse model, whereas a 2-fold higher rate was observed in the p.P23H-RFP model, reaching 12% editing (Figure 1D). To measure editing exclusively in the rod photoreceptors, we analyzed indels at the mRNA level, as *RHO* is expressed only in rod photoreceptors. NGS quantification at the mRNA level showed similar editing efficiency in both models, around 15%, with no significant differences (Figure 1D).

Fluorescence eye fundus imaging was also performed on the injected eyes of the p.P23H-RFP reporter mouse to assess rhodopsin-RFP signal at a macroscopic level. At this high dose of 5E10 vg, we observed strong fluorescence associated with the GFP encoded by the sgRNA-carrying AAV, indicating successful transduction, as well as a decrease in the rhodopsin-RFP signal restricted to the bleb region, suggesting a reduced production of the mutant protein (Figure 1E). Taken together, these results show that dualAAV-FLCas9 is capable of inducing efficient editing *in vivo*.

### High AAV dose induces retinal toxicity at both the structural and functional levels

To determine whether the resulting editing slows retinal degeneration, we measured retinal thickness at the injected side by OCT. However, we observed significant thinning of the injected side in both models, suggesting a toxic effect of the dualAAV-FLCas9 (Figure 2A). To rule out a toxicity effect related to DNA cleavage by CRISPR/Cas9, we quantified retinal thickness in the p.P347S model in three groups: buffer-injected negative controls, dualAAV-FLCas9-injected mice, and mice injected with 5E10 vg of the sgRNA vector alone which does not induce editing. Retinal thickness on the injected side was decreased in both AAV-injected groups relative to buffer-injected controls (Figure 2B).

**Figure 2.**
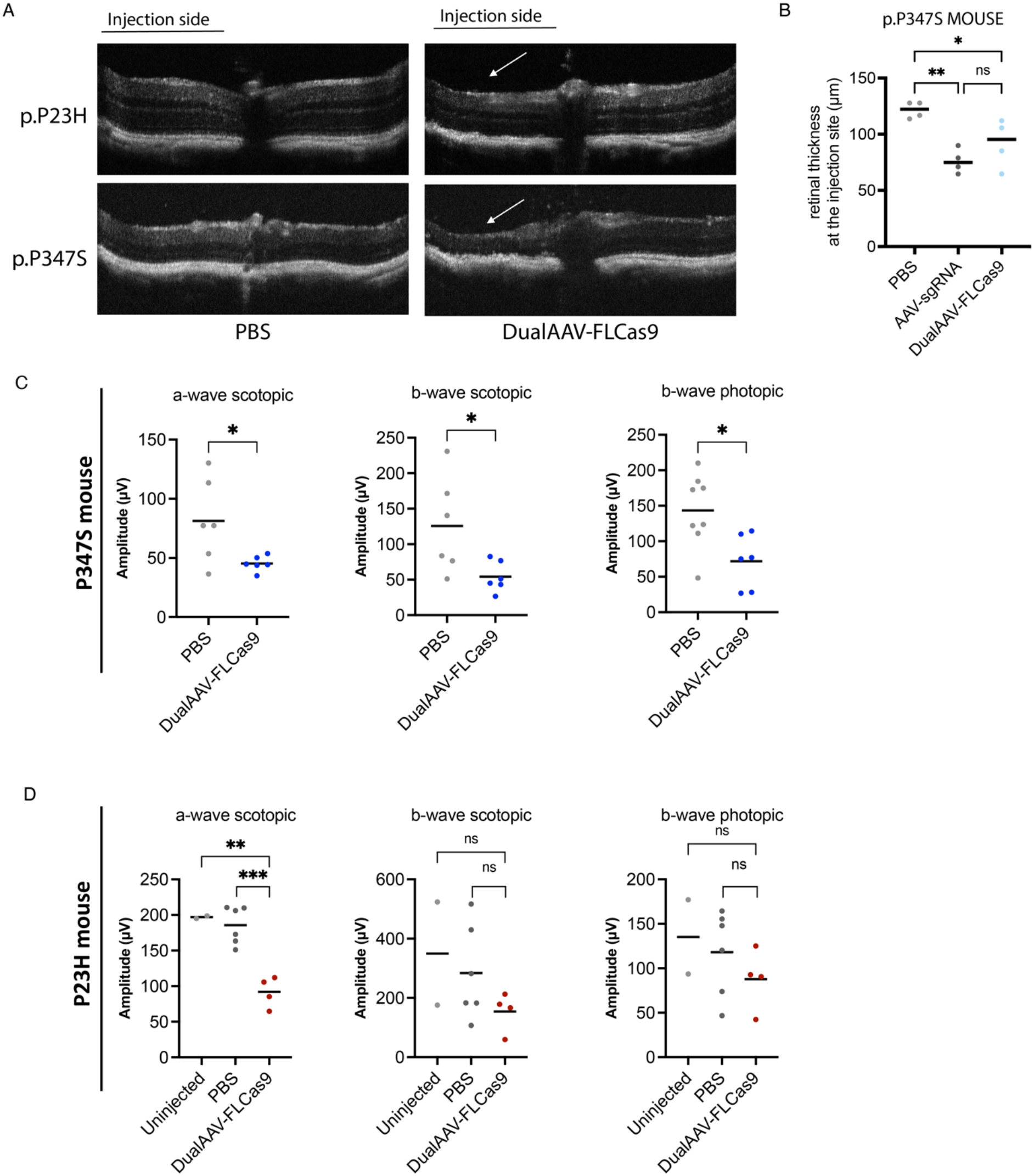
ERG and OCT analysis after 5E10vg dualAAV-FLCas9 injections. **A.** OCT scan of PBS control injected and dual AAV CRISPR injected retinas. Arrow is showing the injection site and the thinning of the retina. **B.** Quantification of the retinal thickness on the injected side on the OCT scan of p.P347S mice injected. **C and D.** ERG scotopic and photopic responses in p.P347S **(C)** and p.P23H mice **(D)**.

We next investigated whether this structural toxicity was reflected at the functional level and performed ERG to measure scotopic (dark-adapted) and photopic (light-adapted) responses in both models. At the highest light stimulus intensities tested (20 cd·s/m2 scotopic and 50 cd·s/m2 photopic), in p.P347S mice, scotopic a-wave, scotopic b-wave and photopic responses were significantly decreased, demonstrating AAV dose-related toxicity (Figure 2C). In p.P23H mice, only the a-wave response was significantly reduced; b-wave and photopic amplitudes also showed a trend toward a decrease (Figure 2D). In both models, the high AAV dose had a deleterious effect on retinal function.

### Retinal degeneration introduces an editing quantification bias in the neural retina

During the initial editing analysis, we observed a discrepancy in gene editing efficiency at the DNA level between the two mouse models despite similar experimental conditions. We first hypothesized that this twofold difference was due to the number of target copies in each genome. The p.P347S mouse harbors two copies of the *hRHO* transgene, whereas the p.P23H mouse harbors a single copy, potentially diluting editing efficiency in the former line. We therefore targeted another photoreceptor-expressed gene, mouse Sag (mSag), as we had previously selected an efficient guide targeting this gene ^18^ which is present in two copies per genome in both models. Subretinal injection of dualAAV-FLCas9 targeting mSag was performed in both mouse models at a total dose of 5E10 vg. NGS analysis of gDNA showed around 4% gene editing efficiency in p.P347S and 12% in p.P23H, indicating that the difference persisted despite an identical target copy number and ruling out a copy-number-dependent effect on editing quantification (Figure 3A).

**Figure 3.**
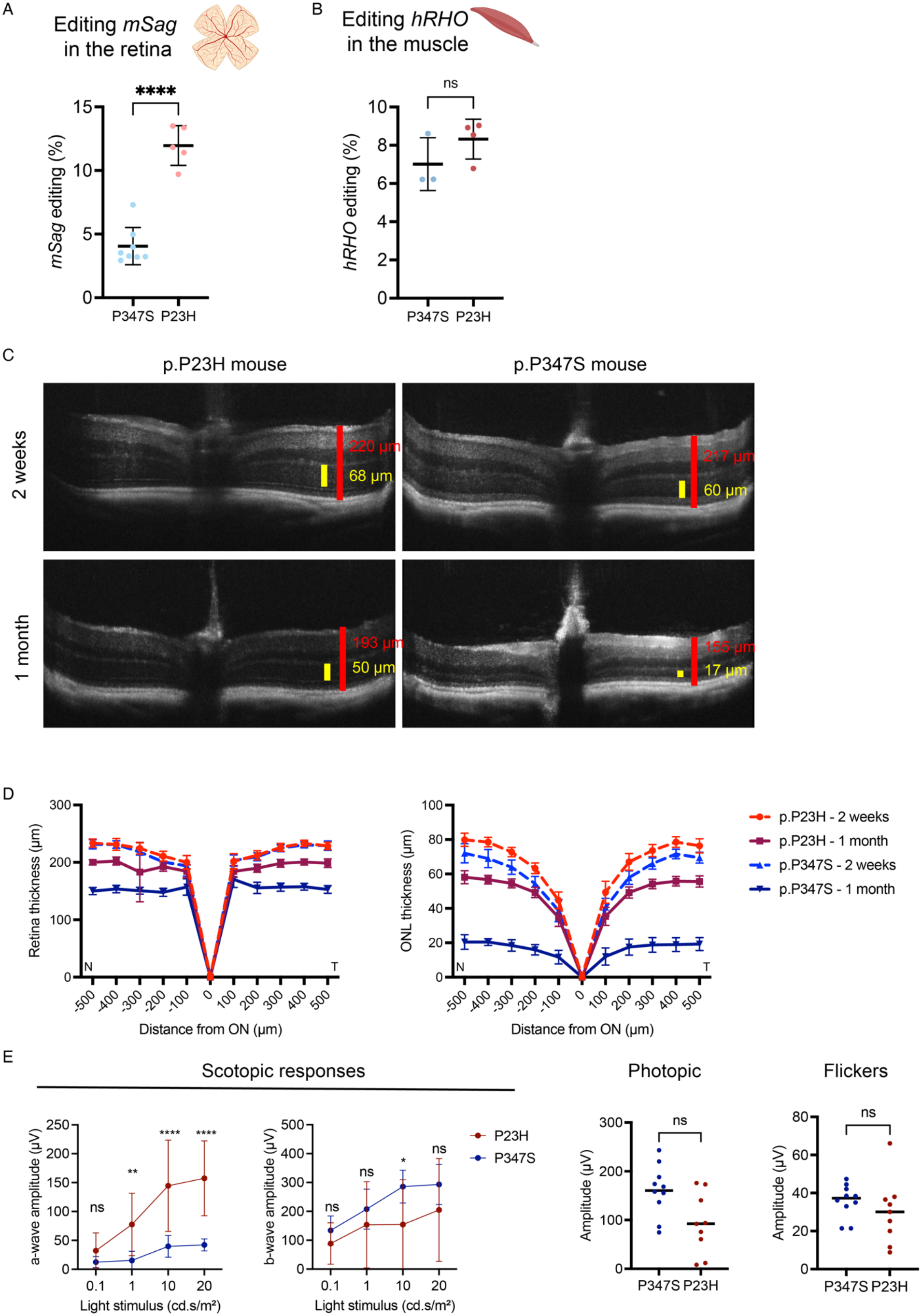
Phenotypic and functional characterization of p.P23H and p.P347S mouse models and editing differences between models. **A.** Gene editing quantification on the *mSag* gene in the gDNA of whole neural retina. **B.** Gene editing quantification on *hRHO* transgene in injected muscles. **C.** Representative images of p.P23H and p.P347S retinas acquired by SD-OCT. Mean values of retinal thickness (in red) and ONL thickness (in yellow) were indicated. **D.** Retina and ONL thicknesses measured for p.P23H and p.P347S mice at 2 weeks (2w) and 1 month (1m) of age (n=11/group). Data are presented as mean ± SD. Statistical significance was assessed using 2-way ANOVA followed by Tukey’s multiple comparison test. **E.** ERG measurements for each model at one month of age. Data are presented as mean ± SD. Statistical significance was assessed using 2-way ANOVA followed by Tukey’s multiple comparison test for scotopic responses. Statistical significance was assessed using Mann Whitney test for photopic and flicker responses.

To determine whether the phenomenon was restricted to the neural retina rather than a systemic effect dependent on the model, we performed intramuscular injections in both models into the mouse thigh. In skeletal muscle, comparable editing efficiencies of 7-8% were found in both models, confirming that the phenomenon was restricted to the retina (Figure 3B).

We then hypothesized that the editing difference might be due to the retinal degeneration. Indeed, the two models exhibit very different degeneration kinetics. At two weeks of age (age in subretinal injections), ONL was about 12% thinner in p.P347S mice compared to p.P23H mice (respectively 68 and 60 μm) (Figure 3C-D). From two weeks to one month of age, both models exhibited a retinal degeneration with a significant decrease of the ONL and the retina. Within two weeks, p.P347S mice have lost 72% of their ONL thickness whereas p.P23H mice have lost only 26% (respectively 50 and 17 μm). Whereas the global retina thickness is decreased by 29% in p.P347S mice from two weeks of age to one month of age whereas the retina thickness is decreased by 12% in p.P23H mice (Figure 3C-D). Thus, p.P347S mice have a more rapid degeneration of their retina. Functionally, although scotopic b-waves were not significantly different, a-waves were significantly decreased in p.P347S compared to p.P23H, reflecting a rod degeneration in p.P347S mice compared to p.P23H mice (Figure 3E). No significant differences were noticed between both models for photopic (p value = 0,053) and flickers responses.

Taken together, these results suggest that the degeneration rate can affect the apparent editing efficiency when this is measured at the gDNA level.

### DualAAV-splitCas9 induces efficient editing at 5E9 vg

Since the dualAAV-FLCas9 did not achieve phenotypic rescue, and high dose of 5E10 vg resulted in signs of toxicity, we switched to a different AAV/CRISPR system at 5E9 vg. We modified the vector originally published by Müller and colleagues, a split-intein adenine base editor ^15^, into a conventional split SpCas9 system, hereafter referred to as “dualAAV-splitCas9” (Figure 4A). Animals were injected following a similar experimental approach and timeline. On fundus imaging, a marked decrease in the rhodopsin-RFP signal was observed in the injected area, suggesting efficient *hRHO* suppression (Figure 4B). Editing efficiency on the whole neural retina was 6% in the p.P347S mouse and, as previously observed with dualAAV-FLCas9, was 2-fold higher in p.P23H-RFP mice, reaching 12% (Figure 4C). We then investigated whether these editing efficiencies were sufficient to achieve structural preservation. However, we quantified by OCT thinning between control and treated group in both models, suggesting a toxic effect of the dualAAV-splitCas9 at 5E9 vg (Figure 4D and 4E).

**Figure 4.**
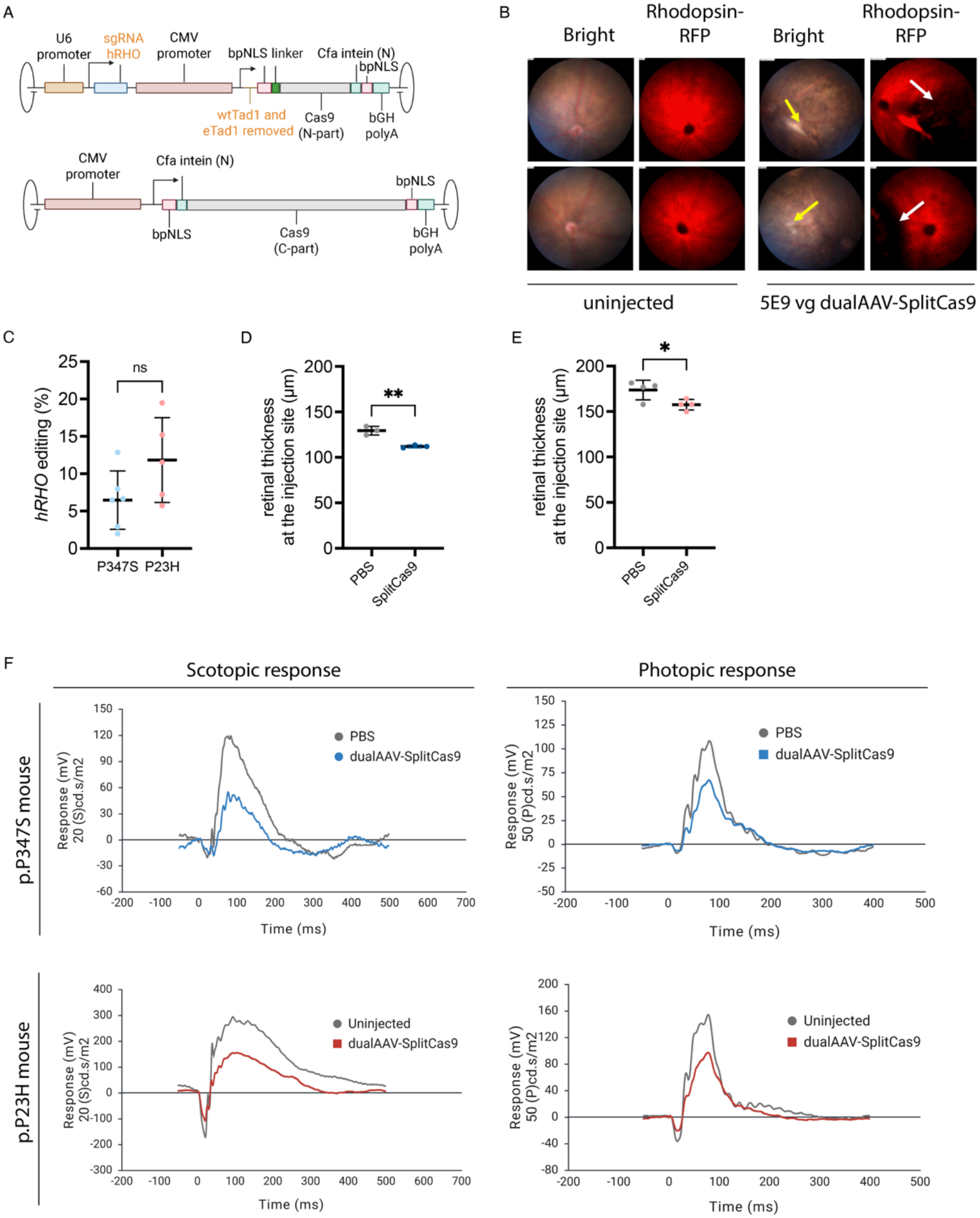
*In vivo* editing using optimized dualAAV-SplitCas9 at 5E9 vg. **A.** AAV constructs of the dualAAV-SplitCas9. Elements modified from Müller et al., 2025 are shown in orange. bpNLS, bipartite nuclear localization signal; bGH polyA, bovine growth hormone polyadenylation signal. **B.** Fluorescent eye fundus imaging of p.P23H-RFP mouse model. **C.** Gene editing quantification on *hRHO* transgene in the gDNA of whole neural retina. **D and E.** OCT measurements of total retinal thickness on the injected side in p.P347S **(D)** and p.P23H mice **(E). F.** ERG scotopic and photopic responses in both models. Mean of n=5.

At the functional level, we analyzed the mean scotopic and photopic responses by ERG in both models comparing control and dualAAV-SplitCas9 treated eyes. In all conditions, dualAAV-splitCas9 treated eyes exhibited decreased amplitudes compared to controls, suggesting impaired retinal function in dualAAV-splitCas9 treated eyes at 5E9 vg (Figure 4F).

### High dose dualAAV-splitCas9 reaches an editing plateau in both models

To see the maximum editing achievable with our experimental settings, and despite the deleterious effect described with dualAAV-FLCas9, we injected dualAAV-splitCas9 at 5E10 vg subretinally in both models, hypothesizing that high editing efficiency might compensate for AAV dose-related cytotoxicity. Gene editing efficiency reached around the same level at the gDNA in both lines with around 30% indels rates, suggesting an “editing plateau” (Figure 5A). At the mRNA level, editing efficiency reached respectively 38 % and 41 % (Figure 5A).

**Figure 5.**
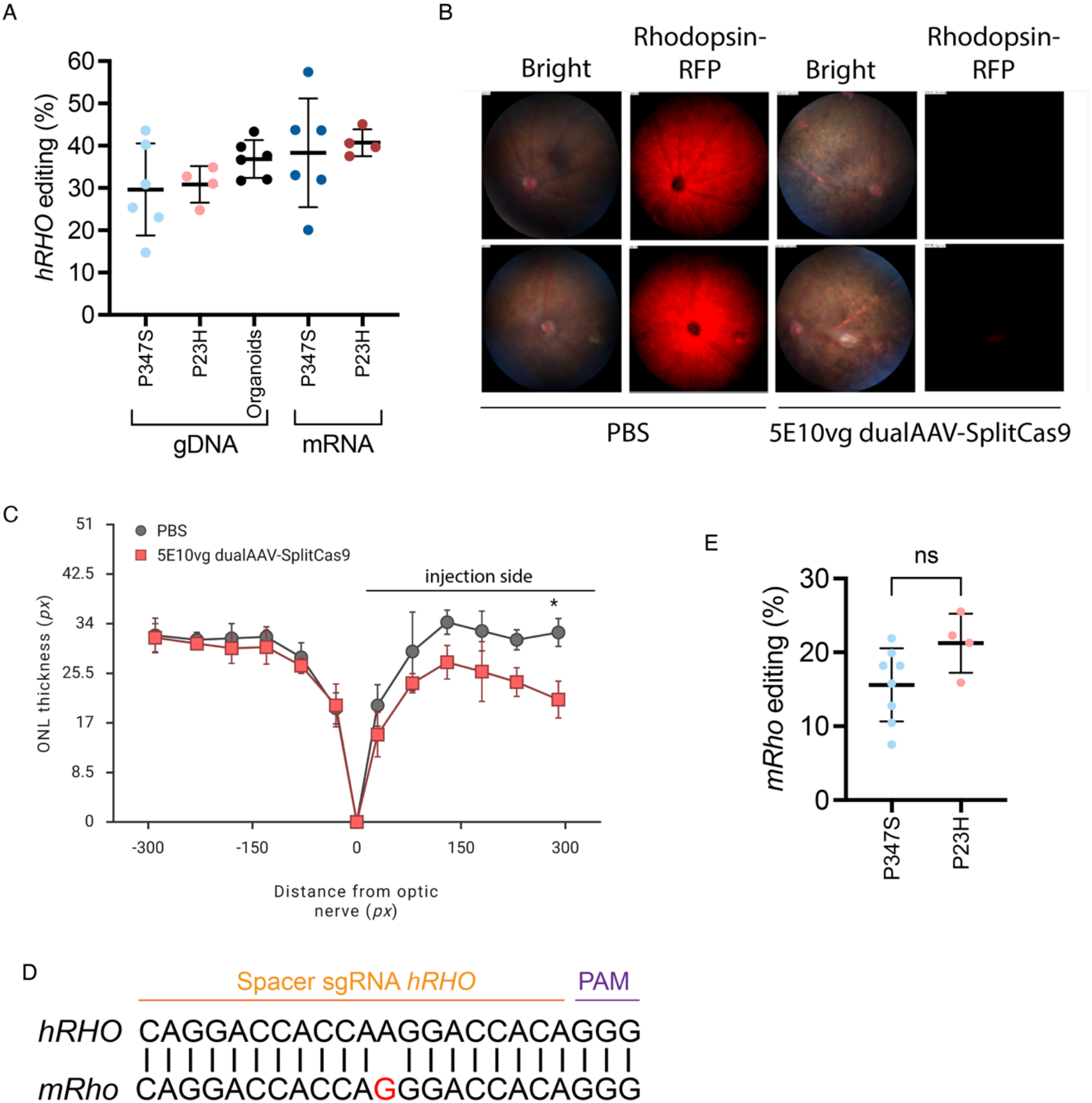
*In vivo* editing of *hRHO* and *mRho* and photoreceptor survival using dualAAV-SplitCas9 at 5E10 vg. **A.** Gene editing quantification on *hRHO* transgene in the gDNA or cDNA of whole neural retina in both *in vivo* models and in IPSc-derived human retinal organoids. **B.** Fluorescent eye fundus imaging of p.P23H-RFP mouse model**. C.** Spider plot of photoreceptor nuclei layer thickness measured by OCT of p.P23H mouse model. **D.** Sequence alignment between *hRHO* and *mRho* of the gRNA region used in this study showing one mismatch at position +9. **E.** Gene editing quantification of unintended editing on the *mRho* locus in the gDNA of whole neural retina in both *in vivo* models.

We also asked whether this construct could achieve comparable editing in human retinal organoids and found similar editing efficiency to those obtained *in vivo* at the gDNA level (Figure 5A), confirming that this level of editing is robust across different models and species. Interestingly, the editing level in the retinal pigment epithelium (RPE), often considered more readily transduced due to its structure and function, was lower than in the neural retina (Supplementary Figure 3), despite the use of a ubiquitous promoter for SpCas9 (CAG), indicating that the editing efficiency is highly dependent on cell type.

*In vivo*, this editing resulted in a significant decrease of the *hRHO* transcript level in both models (Supplementary Figure 4). At the protein level, fluorescence eye fundus revealed a complete loss of visible p.P23H rhodopsin-RFP signal in the injected area suggesting an efficient knockout of mutant *hRHO* (Figure 5B).

As dualAAV-SplitCas9 showed much higher editing efficiency than dualAAV-FLCas9, we suspected that the sCMV promoter driving the expression of SpCas9 in dualAAV-FLCas9 was poorly active in our mouse models. We therefore performed an SpCas9 expression assay. Using photoreceptor-expressed housekeeping gene *Pde6b*, we found SpCas9 expression to be increased by 7-fold in the p.P347S and 3-fold in the p.P23H model when using the dualAAV-splitCas9 compared to the dualAAV-FLCas9, showing a strong increase in detected SpCas9 mRNA (Supplementary Figure 5).

To assess whether achieving 30% editing efficiency was sufficient to protect photoreceptors from degeneration, we performed an OCT analysis in the p.P23H model. We found that the photoreceptor nuclei layer thickness was significantly reduced in the injection area compared to the control group, indicating cytotoxicity of this AAV construct at 5E10 vg (Figure 5C).

To investigate why no rescue was observed, we hypothesized that the *hRHO* sgRNA used in this study might be targeting a conserved region in the *mRho* gene, which is normally spared by the experimental strategy presented here, which could also explain, at least in part, the reduced amplitudes of ERG retinal responses observed at 5E9 vg (Figure 4F).

Sequence analysis of the *hRHO* sgRNA against the genomic *mRho* sequence revealed a single mismatch at position +9 from the GGG PAM (Figure 5D). After injection of dualAAV-SplitCas9 at 5E10 vg, unintended *mRho* editing reached 15% in p.P347S and 20% in p.P23H, indicating a strong double knockout of both mutant *hRHO* and wild-type *mRho* (Figure 5E).

## DISCUSSION

In this study, we compared two dual-AAV CRISPR/Cas9 systems in two mouse models of RHO-associated adRP, a slowly degenerating p.P23H-RFP strain and a rapidly degenerating p.P347S strain. At 5E10 vg, the optimized split-intein system (dualAAV-SplitCas9) reached editing levels of around 40% on the mRNA of whole neural retina extracts. However, this high dose led to thinning of the ONL and did not preserve retinal structure or function *in vivo*. Interestingly, editing efficiencies of the gDNA measured on whole neural retina differed between the two models but this difference disappeared when quantification was restricted to photoreceptors or when reaching an “editing plateau”.

The rationale for developing suppression-and-replacement gene therapies is that they are mutation-independent, and therefore applicable across the full spectrum of *RHO* variants rather than to individual mutations. This premise, however, is rarely tested. Most studies evaluate a given strategy in a single model carrying a single mutation. Few studies have applied CRISPR editing across more than one model or genetic background ^9,13^, and such comparisons remain the exception. Evaluating two models with distinct mutations and degeneration kinetics was therefore central to the design of this study.

We also compared two AAV constructs to determine how they perform *in vivo*. We first tested the system described by Wu and colleagues, originally employed in a humanized p.C110R model, which achieved 17% editing efficiency in the whole neural retina ^10^. It should be noted that the authors used two gRNAs, the reported efficiency corresponding to the sum of the indels generated by each guide together with inter-guide deletions. Reported editing efficiencies are thus method- and model-dependent, reflecting both the guide strategy used and the extent of photoreceptor loss at the time of quantification. In our hands, in the p.P347S and p.P23H-RFP stains, dualAAV-FLCas9 achieved low editing efficiency at 5E9 vg and substantial editing at 5E10 vg, but the higher dose was accompanied by retinal thinning that also occurred in vector-injected controls, precluding structural and functional rescue *in vivo*. Across both vector systems, the difference in editing efficiency measured between the p.P347S and p.P23H-RFP models proved to be condition-dependent rather than intrinsic. With dualAAV-FLCas9, a difference was detected at the gDNA level at both doses tested (5E9 and 5E10 vg), whereas with dualAAV-SplitCas9 it was observed only at the lower dose, editing efficiencies converging at the higher one. In both systems, however, this difference was abolished when editing was quantified at the mRNA level, which restricts the measurement to photoreceptors. These observations converge on a single interpretation: bulk sequencing of the neural retina samples a mixture of transduced photoreceptors, untransduced photoreceptors (within the bleb region but also outside the bleb) and untransduced inner retinal cells, and the relative contribution of each compartment differs between models according to the extent of photoreceptor loss. The difference measured on gDNA therefore reflects the composition of the sequenced tissue rather than a difference in the capacity of either model to undergo editing.

The convergence of editing efficiencies at the higher dose of dualAAV-SplitCas9 was not further resolved in this study. It may reflect saturation of editing within transduced photoreceptors, or saturation of transduction itself, the pool of photoreceptors reachable by subretinal injection being already fully targeted at this dose.

Despite the substantial editing achieved with dualAAV-SplitCas9, we observed neither preservation of retinal thickness nor functional rescue by ERG in treated eyes. This absence of benefit likely reflects several converging factors, including the substantial unintended editing of the endogenous mouse *Rho* gene, which is required for outer segment formation and rod survival ^19,20^. Without rhodopsin supplementation, efficient editing of the endogenous allele is therefore expected to compound, rather than counteract, the ongoing degeneration. Ultimately, a replacement cassette resistant to the *hRHO*-targeting sgRNA will be required. Developing such a cassette is itself a major challenge for the suppression-and-replacement field, as the window of acceptable expression is narrow: insufficient rhodopsin provides limited or no rescue, whereas excess rhodopsin has been reported to induce degeneration with mislocalization of the overexpressed protein ^21–23^.

Together, our results identify two considerations for the preclinical evaluation of gene editing in inherited retinal degeneration: the choice of a vector architecture that optimizes nuclease expression, and the compartment in which editing efficiency is quantified, since measurements performed on the DNA of the whole neural retina can introduce a bias even across otherwise comparable experimental conditions. Comparable measurements are a prerequisite for defining a therapeutic threshold, without which it remains difficult to assess whether the editing levels achieved here are sufficient. Even then, a single universal threshold is unlikely, though not primarily because of degeneration kinetics. In the models used here, degeneration is compressed into a few weeks, so its rate dominates both the biology and the measurement. In patients, the same process unfolds over decades, and the variable that matters is less the rate of degeneration than the point along that trajectory at which the vector is delivered. Framed this way, the two limitations identified in this study converge on the same quantity: the number of photoreceptors still present at the time of injection sets both how much editing can be measured and how much benefit can be obtained. A therapeutic threshold is therefore more likely to be definable relative to residual photoreceptor number than as a single percentage of edited alleles, which makes the design of future trials as much of patient selection and the timing of intervention as of vector optimization. Establishing that relationship, alongside a replacement cassette resistant to the targeting sgRNA, is the next step for suppression-and-replacement approaches in RHO-associated adRP.

## MATERIAL AND METHODS

### sgRNA design

The sgRNA used in this study were designed using CRISPOR online tool (https://crispor.gi.ucsc.edu/) and tested in two previous publications. sgRNA *hRHO* is referred to as sgRNA 7 in Pulman and colleagues 2025 ^24^ . sgRNA *mSag* is referred as sgRNA Sag exon 8 in Pulman and colleagues *2024* ^18^. Both spacer sequences (5’-3’) are available in Supplementary table 1.

### AAV design and titration

The experimental design compared two distinct AAV CRISPR systems. The full-length SpCas9 construct, as previously described by Wu and colleagues, uses an sCMV promoter (miniaturized CMV) to drive nuclease expression. The sgRNA is encoded in a second vector ^10^. The split-CRISPR system consisted of two AAV vectors, each expressing one split-intein-fused half of SpCas9 (N-terminal or C-terminal) under a full-length CMV promoter. The sgRNA cassette was included in the vector encoding the N-terminal half. We adapted the dual-AAV split-intein architecture reported by Müller et al., replacing the base-editing module with the canonical SpCas9 nuclease ^15^. Specifically, the base editing domain was removed and replaced with a custom linker. Additionally, the N-terminal SpCas9 D10A mutation was reverted to the wild-type aspartic acid. Detailed sequences for all viral constructs are provided in Supplementary Data 1. Virus construct plasmids were ordered from VectorBuilder.

AAV vectors were produced as previously described using the co-transfection method and purified by iodixanol gradient ultracentrifugation ^25^. For *in vivo* injection, AAV8 was used. For organoids transduction, AAV2.GL was used ^26^. AAV vector stocks were titrated by quantitative polymerase chain reaction (qPCR) ^27^ using SYBR Green (Thermo Fisher Scientific).

### Mouse models

All animal experiments were performed in accordance with the NIH Guide for Care and Use of Laboratory Animals (National Academies Press, 2011). All manipulations were performed in accordance with the Association for research in vision and ophthalmology (ARVO) Statement for the Use of Animals in Ophthalmic and Vision Research. The protocols were approved by the Local Animal Ethics Committees and conducted in accordance with Directive 2010/63/EU of the European Parliament. The project was evaluated by the CEEA 05 (Ethical Committee in Animal Experimentation 05) and approved by the MESRI (“Ministère de l’Enseignement Supérieur, de la Recherche et de l’Innovation,” France). The approval number of the projects from the animal facility is: B-75-12-02 and C-75-12-02. This study used two *RHO*-associated adRP mouse models. The *hRHO* p.P347S mouse was originally from Li and colleagues and subsequently modified in our laboratory, while the second mouse harbored the *hRHO* p.P23H mutation, previously established by Robichaux and colleagues ^4,28,29^. All animals used in this study are heterozygous.

### Subretinal injection

Mice at P14 (postnatal day 14) were anesthetized using inhaled isoflurane (Isorane, Axience) and received analgesia using buprenorphine (Buprécare, Axience). Mydriasis was induced with 0.5% tropicamide (Mydriaticum, THEA) and 10% phenylephrine hydrochloride (Néosynéphrine, Europhta), and local corneal anesthesia was performed using 0.4% oxybuprocaine chlorohydrate (THEA). Lubrithal (Dechra) was applied to the cornea and a glass coverslip was placed on the eye to allow visualization of the fundus. A 1:1 mixture of the dual-AAV8 system vectors was delivered subretinally for a total of 1 μL. A pre-hole was first made through the sclera with a 30-gauge needle, through which a Hamilton syringe fitted with a 33-gauge blunt needle (World Precision Instruments) was introduced to deliver the vector into the subretinal space. Immediately after the injection, Fradexam ointment (TVM) was applied as post-injection care. Injections were performed bilaterally, with each eye receiving identical treatment (e.g., buffer or AAV). In case of hemorrhage after subretinal delivery, the affected eyes were excluded from the analysis. All the animals were euthanized using a CO2 inhalation protocol, followed by cervical dislocation. For genomic editing quantification, the neural retinas were dissected 3 weeks post-injection, then stored at −70°C for future DNA/RNA extraction in 300 µL of DNA/RNA shield buffer (Ozyme).

### Intramuscular injection

For the intramuscular administrations, mice were anesthetized using isoflurane inhalation. Local analgesia was provided by applying viscous xylocaine to the leg prior to the procedure. A total volume of 10 μL of AAV8 vector, at a concentration of 5E10 vg/μL, was then injected directly into the thigh skeletal muscles using an insulin syringe fitted with a 30G needle.

### Eye fundus imaging

Three weeks following the injections, eye fundus imaging was performed on animals maintained under isoflurane-induced anesthesia (Isorane, Axience). Pupils were dilated with 0.5% tropicamide (Mydriaticum, Thea) and 5% phenylephrine hydrochloride (Neosynephrine, Europhta). Eye hydration was maintained throughout the procedure using Lubrithal ophthalmic lubricant (Dechra). Finally, fundus imaging in both bright-field and fluorescence modes was performed using the Micron IV system (Phoenix Micron).

### SD-OCT imaging

Three weeks following the injections, retinal thickness was evaluated using spectral-domain optical coherence tomography (SD-OCT). Following anesthesia induction via isoflurane (Isorane, Axience), mydriasis was achieved using 0.5% tropicamide and 5% phenylephrine hydrochloride. Mice were positioned in front of a Bioptigen 840 nm HHP system, with 0.9% NaCl buffer applied throughout the session to ensure corneal hydration. Representative images were captured with the optic nerve head centered (for figures) and in the periphery at the position of the subretinal bleb (for quantifications), utilizing a rectangular scan protocol (1000 A-scans per B-scan; 100 B-scans per frame) or, for figures, a linear scan protocol (1000 A-scans per B-scan; 20 repeated B-scans, centered on the optic nerve head). For the OCT images shown in the figures, five of the 20 repeated B-scans are averaged. Subsequent image processing was conducted using ImageJ. Retina and ONL thickness were manually measured with ImageJ at 5 different points on each side of the optic nerve head.

### Electroretinogram

Following an overnight period of dark adaptation, mice were anesthetized using a Kétamidor (Axience), Rompun (Elanco) cocktail (80 mg/kg and 8 mg/kg, respectively). Mydriasis was induced bilaterally with 0.5% tropicamide and 5% phenylephrine hydrochloride. Local corneal anesthesia was performed using 0.4% oxybuprocaine chlorohydrate, and Lubrithal was applied to preserve corneal hydration and conductivity. The electrode configuration consisted of a reference electrode at the forehead, a ground electrode near the tail, and corneal contact lens electrodes (Mayo Corporation). ERG responses were were recorded with an Espion E3 system coupled to a ColorDome D125 Ganzfeld stimulator (Diagnosys LLC). The “scotopic protocol” involved five flashes of increasing luminance (from 0. 1 to 20 cd·s/m²), with results averaged across five iterations per intensity. Subsequently, mice were adapted to light by a 20 cd·s/m² background for 5 minutes prior to photopic assessments (0.1 to 50 cd·s/m²; in the present work, only the highest intensity is presented). Flickers responses were recorded at 10 Hz.

### hiPSc derived-human retinal organoids cell culture and transduction

Organoid generation was based on our previously established adherent hiPSC differentiation ^30,31^. hiPSCs came from a single cell line of a healthy donor, referred to as clone 5F, reprogrammed from adult human Müller glial cells as described in SlembrouckBrec et al. ^30^. Retinal organoids were transduced at D150 of differentiation, according as previously described ^24^.

### DNA amplicon sequencing via Next-Generation sequencing

Genomic DNA and total RNA were co-isolated from entire mouse neural retinas using the Quick-DNA/RNA Microprep Plus Kit (Ozyme), following the manufacturer’s protocol. For PCR amplification, 50 ng of genomic DNA per sample was used as a template, and PrimeSTAR GXL DNA polymerase (Takara) was added according to manufacturer’s instructions. The specific primer sets employed for target amplification are detailed in Supplementary Table 2. Following amplification, the resulting products were purified with the NucleoSpin PCR and gel kit (Macherey-Nagel) according to provided guidelines.

**P**urified PCR products were processed via Next-Generation Sequencing at the Massachusetts General Hospital DNA Core (https://dnacore.mgh.harvard.edu/new-cgi-bin/site/pages/index.jsp). The resulting interleaved Fastq files were subsequently processed using CRISPResso2. Following the developers’ recommendations, the spacer (5ʹ-3ʹ) and amplicon sequences were provided, and default parameters were used. The final editing efficiencies were determined based on the first output figure representing modified reads as specified by the software developers.

### DNAse treatment and reverse transcription

Total RNA isolation was carried out with the Quick-DNA/RNA Microprep Plus Kit (Ozyme), followed by TURBO DNAse (Invitrogen) treatment to eliminate genomic DNA contamination, both according to the manufacturer’s protocols. Subsequently, cDNA was synthesized from the purified RNA using Superscript IV Reverse Transcriptase (Invitrogen). Only mRNA was reverse transcribed, using oligo dT as initial primers.

### qPCR

Quantitative PCR was performed using PowerSYBR Green PCR Master Mix (Thermo Fisher Scientific) according to manufacturer’s instructions. Each reaction well contained 10 ng of cDNA and was run in duplicate; any duplicates exhibiting a Ct standard deviation greater than 0.5 were excluded from the analysis. For the specific evaluation of h*RHO* and SpCas9 expression, the 2^−ΔΔ*Ct*^ method was applied. These levels were normalized against the photoreceptor-expressed housekeeping gene, *Pde6b*. The specific primer sets employed for target amplification are detailed in Supplementary Table 2.

### Statistical analysis

Statistical analyses were been performed using GraphPad Prism for all scatter dot plots except Figure 4F and 5C made with BioRender. For all scatter dot plots, each data point (dot) represents one eye; bars show mean +/- SD. P values were determined by two-tailed parametric paired Student’s t test for the analyses where two conditions are compared or by ordinary one-way ANOVA test, Dunnett’s multiple comparisons test when more than two conditions were compared. Statistical significance on figures is depicted as: ns= non-significant, *P* ≥ 0.05; *, *P* < 0.05; **, *P* < 0.01; ***, *P* < 0.001; ****, *P* < 0.0001.

## Supporting information

Supplementary results

## Acknowledgments

The authors would like to thank Melissa Desrosiers and Noémie Guedj for AAV production and Camille Robert for the retinal organoids culture.

## Funding supports

- Fondation pour la Recherche Médicale (FRM SPF201909009287) supported J.P.
- Foundation Fighting Blindness (PPA-0922-0840-INSERM)
- LABEX LIFESENSES (ANR-10-LABX-65)
- IHU FOReSIGHT (ANR-18-IAHU-01)
- AFM-Téléthon (ID 28641)
- Inserm
- Sorbonne Université
- Paris Ile-de-France Region (DIM C-Brains and BioConvS).

## Author contributions

H.M., J.P. and D.D. designed the study and the experiments, and wrote the manuscript. H.M. designed the constructs. H.M. and J.P. performed subretinal injections in mice. C.P. performed the in vivo characterization of the mouse lines (OCT and ERG). M.C. performed intramuscular injections. H.M., M.C. and J.D. performed in vivo analyses (fundus imaging, OCT and ERG) on injected mice. H.M. and A.C. dissected mouse eyes, performed DNA/RNA extraction, and prepared and analyzed NGS samples. A.C. and J.P. performed and analyzed the organoid transductions. H.M. performed and analyzed qPCR.

## Declaration of interests

D.D. is a co-inventor on patent #9193956 (Adeno-associated virus virions with variant capsid and methods of use thereof), with royalties paid to Adverum Biotechnologies and on pending patent applications on noninvasive methods to target cone photoreceptors (EP17306429.6 and EP17306430.4) licensed to Gamut Tx now SparingVision. D.D. also has personal financial interests in Tenpoint Tx. and SparingVision, outside the scope of the submitted work.

## AI disclosure

Generative AI (Claude, Anthropic, model Opus, accessed at claude.ai, November-December 2026) was used solely for English language editing of author-written text. The authors reviewed and approved all AI-assisted edits.

## Notes

### Competing Interest Statement

The authors have declared no competing interest.

## REFERENCES

1. Hartong DT, Berson EL, Dryja TP. Retinitis pigmentosa. The Lancet. 2006;368(9549):1795–1809. doi:10.1016/S0140-6736(06)69740-7

2. Athanasiou D, Aguila M, Bellingham J, et al. The molecular and cellular basis of rhodopsin retinitis pigmentosa reveals potential strategies for therapy. Progress in Retinal and Eye Research. 2018;62:1–23. doi:10.1016/j.preteyeres.2017.10.002

3. Silva AJ, Frankland PW, Marowitz Z, et al. A mouse model for the learning and memory deficits associated with neurofibromatosis type I. Nat Genet. 1997;15(3):281–284. doi:10.1038/ng0397-281

4. Li T, Snyder WK, Olsson JE, Dryja TP. Transgenic mice carrying the dominant rhodopsin mutation P347S: Evidence for defective vectorial transport of rhodopsin to the outer segments. Proceedings of the National Academy of Sciences of the United States of America. 1996;93(24):14176–14181. doi:10.1073/pnas.93.24.14176

5. Cao SS, Kaufman RJ. Unfolded protein response. Current Biology. 2012;22(16):R622–R626. doi:10.1016/j.cub.2012.07.004

6. Lobanova ES, Finkelstein S, Skiba NP, Arshavsky VY. Proteasome overload is a common stress factor in multiple forms of inherited retinal degeneration. Proc Natl Acad Sci USA. 2013;110(24):9986–9991. doi:10.1073/pnas.1305521110

7. Pulman J, Sahel JA, Dalkara D. New Editing Tools for Gene Therapy in Inherited Retinal Dystrophies. CRISPR J. Published online May 3, 2022. doi:10.1089/crispr.2021.0141

8. Bakondi B, Lv W, Lu B, et al. In Vivo CRISPR/Cas9 Gene Editing Corrects Retinal Dystrophy in the S334ter-3 Rat Model of Autosomal Dominant Retinitis Pigmentosa. Molecular Therapy. 2016;24(3):556–563. doi:10.1038/mt.2015.220

9. Tsai YT, Wu WH, Lee TT, et al. Clustered Regularly Interspaced Short Palindromic Repeats-Based Genome Surgery for the Treatment of Autosomal Dominant Retinitis Pigmentosa. Ophthalmology. 2018;125(9):1421–1430. doi:10.1016/j.ophtha.2018.04.001

10. Wu WH, Tsai YT, Huang IW, et al. CRISPR genome surgery in a novel humanized model for autosomal dominant retinitis pigmentosa. Molecular Therapy. Published online February 10, 2022. doi:10.1016/J.YMTHE.2022.02.010

11. Hoang DA, Liao B, Zheng Z, Xiong W. Mutation-independent gene knock-in therapy targeting 5ʹUTR for autosomal dominant retinitis pigmentosa. Signal Transduction and Targeted Therapy. 2023;8(1):100. doi:10.1038/S41392-022-01308-0

12. Yan Z, Yao Y, Li L, et al. Treatment of autosomal dominant retinitis pigmentosa caused by RHO-P23H mutation with high-fidelity Cas13X in mice. Molecular Therapy - Nucleic Acids. 2023;33:750–761. doi:10.1016/J.OMTN.2023.08.002

13. Sun X, Liang C, Chen Y, et al. Knockout and replacement gene surgery to treat rhodopsin-mediated autosomal dominant retinitis pigmentosa. Human Gene Therapy. Published online February 18, 2024. doi:10.1089/hum.2023.201

14. Esposito F, Padmanabhan A, Rhiel M, et al. Targeted insertion of an optimized donor DNA is effective in a humanized mouse model of dominant retinitis pigmentosa. CR Med. 2026;0(0). doi:10.1016/j.xcrm.2026.103047

15. Muller A, Sullivan J, Schwarzer W, et al. High-efficiency base editing in the retina in primates and human tissues. Nat Med. Published online January 8, 2025:1–12. doi:10.1038/s41591-024-03422-8

16. She K, Liu Y, Zhao Q, et al. Dual-AAV split prime editor corrects the mutation and phenotype in mice with inherited retinal degeneration. Sig Transduct Target Ther. 2023;8(1):57. doi:10.1038/s41392-022-01234-1

17. Kosaka M, Sajiki AF, Fujita K, et al. Evaluation of the loading capacity and patterns of packaged DNA in AAV genomes of different sizes using long-read sequencing. Molecular Therapy Methods & Clinical Development. 2025;33(2). doi:10.1016/j.omtm.2025.101474

18. Pulman J, Botto C, Malki H, et al. Direct delivery of Cas9 or base editor protein and guide RNA complex enables genome editing in the retina. Molecular Therapy Nucleic Acids. 2024;35(4). doi:10.1016/j.omtn.2024.102349

19. Lem J, Krasnoperova NV, Calvert PD, et al. Morphological, physiological, and biochemical changes in rhodopsin knockout mice. Proc Natl Acad Sci USA. 1999;96(2):736–741. doi:10.1073/pnas.96.2.736

20. Ail D, Nava D, Hwang IP, et al. Inducible nonhuman primate models of retinal degeneration for testing end-stage therapies. Science Advances. 2023;9(31):eadg8163. doi:10.1126/sciadv.adg8163

21. Cideciyan AV, Sudharsan R, Dufour VL, et al. Mutation-independent rhodopsin gene therapy by knockdown and replacement with a single AAV vector. Proceedings of the National Academy of Sciences of the United States of America. 2018;115(36):E8547–E8556. doi:10.1073/pnas.1805055115

22. Orlans HO, Barnard AR, Patrício MI, McClements ME, MacLaren RE. Effect of AAV-Mediated Rhodopsin Gene Augmentation on Retinal Degeneration Caused by the Dominant P23H Rhodopsin Mutation in a Knock-In Murine Model. Human Gene Therapy. 2020;31(13-14):730–742. doi:10.1089/hum.2020.008

23. Kandoi S, Martinez C, Chen KX, et al. Disease modeling and pharmacological rescue of autosomal dominant retinitis pigmentosa associated with RHO copy number variation. Eade K, Smith LE, eds. eLife. 2024;12:RP90575. doi:10.7554/eLife.90575

24. Pulman J, Malki H, Oudin P, et al. Retinal organoids mirror CRISPR-Cas9 gene editing efficiency observed *in vivo*. Molecular Therapy Methods & Clinical Development. 2025;33(4):101627. doi:10.1016/j.omtm.2025.101627

25. Choi VW, Asokan A, Haberman RA, Samulski RJ. Production of Recombinant Adeno-Associated Viral Vectors. Current Protocols in Human Genetics. 2007;53(1):12.9.1-12.9.21. doi:10.1002/0471142905.hg1209s53

26. Pavlou M, Tessmer K, Hammer J, et al. Transplanted human photoreceptors differentially survive, incorporate, and mature in mildly and severely degenerated mouse retinae. Mol Ther Adv. 2026;34(4):201866. doi:10.1016/j.omta.2026.201866

27. Aurnhammer C, Haase M, Muether N, et al. Universal real-time PCR for the detection and quantification of adeno-associated virus serotype 2-derived inverted terminal repeat sequences. Human gene therapy methods. 2012;23(1):18–28. doi:10.1089/HGTB.2011.034

28. Berger A, Lorain S, Joséphine C, et al. Repair of Rhodopsin mRNA by Spliceosome-Mediated RNA Trans -Splicing: A New Approach for Autosomal Dominant Retinitis Pigmentosa. Molecular Therapy. 2015;23(5):918–930. doi:10.1038/mt.2015.11

29. Robichaux MA, Nguyen V, Chan F, et al. Subcellular localization of mutant P23H rhodopsin in an RFP fusion knockin mouse model of retinitis pigmentosa. Disease Models & Mechanisms. Published online March 11, 2022. doi:10.1242/DMM.049336

30. Slembrouck-Brec A, Rodrigues A, Rabesandratana O, et al. Reprogramming of Adult Retinal Müller Glial Cells into Human-Induced Pluripotent Stem Cells as an Efficient Source of Retinal Cells. Stem Cells International. 2019;2019:1–13. doi:10.1155/2019/7858796

31. Reichman S, Slembrouck A, Gagliardi G, et al. Generation of Storable Retinal Organoids and Retinal Pigmented Epithelium from Adherent Human iPS Cells in Xeno-Free and Feeder-Free Conditions. Stem cells (Dayton, Ohio). 2017;35(5):1176–1188. doi:10.1002/stem.2586

