## Supplementary results for "CRISPR editing efficiency in RHO-associated retinitis pigmentosa depends on dual-AAV architecture and retinal degeneration"

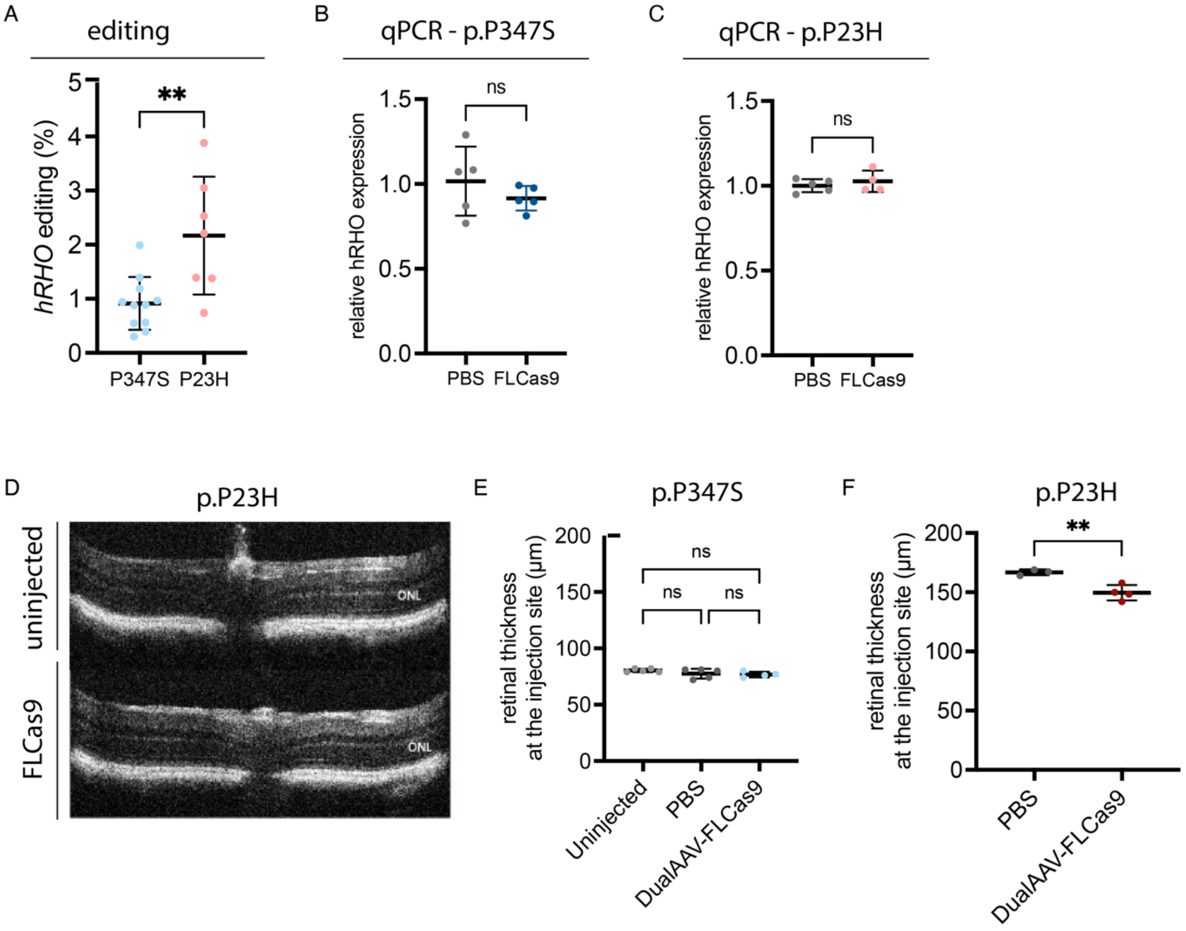


**Supplementary Figure 1. Subretinal delivery of 5E9 vg dualAAV-FLCas9 results in low editing efficiency without changing *hRHO* transcript levels or retinal structure.**
**A.** Gene editing quantification on *hRHO* transgene in the gDNA of the whole neural retina in both models. **B and C.** RT-qPCR quantification of *hRHO* transcript levels at 3 weeks post-injection, normalized to *PDE6b* (expressed in the photoreceptors). Mean ± SD. In pP.P34S mice **(B)** or p.P23H mice **(C)**. **D.** Representative OCT images in p.P23H 3 weeks post-injections. **E and F.** OCT-based retinal thickness quantification within the subretinal bleb in p.P347S mice **(E)** or in pP.23H mice **(F)**. Mean ± SD.

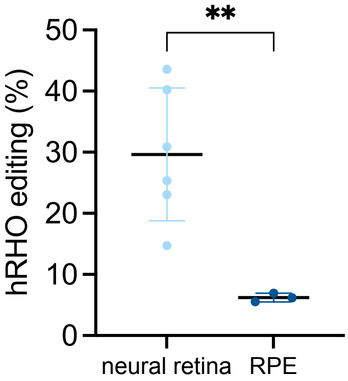


**Supplementary Figure 3.** Gene editing quantification on *hRHO* transgene in the gDNA of the of the whole neural retina or the whole RPE after subretinal injection of 5E10 vg dualAAV-SplitCas9

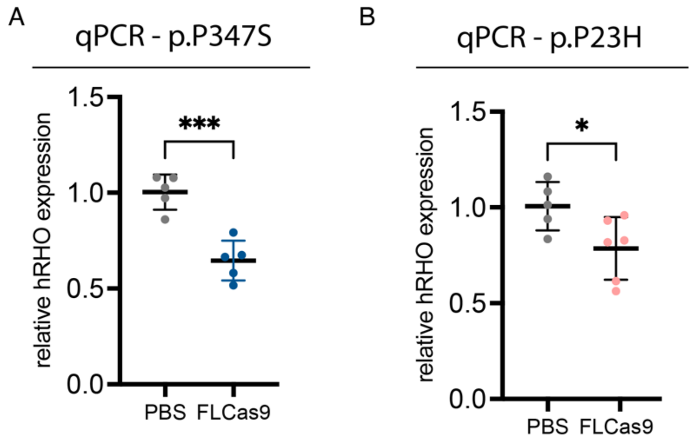


**Supplementary Figure 4.** RT-qPCR h*RHO* expression quantification in high dose ($5^{E}10$vg) AAV CRISPR treated eyes in both models.

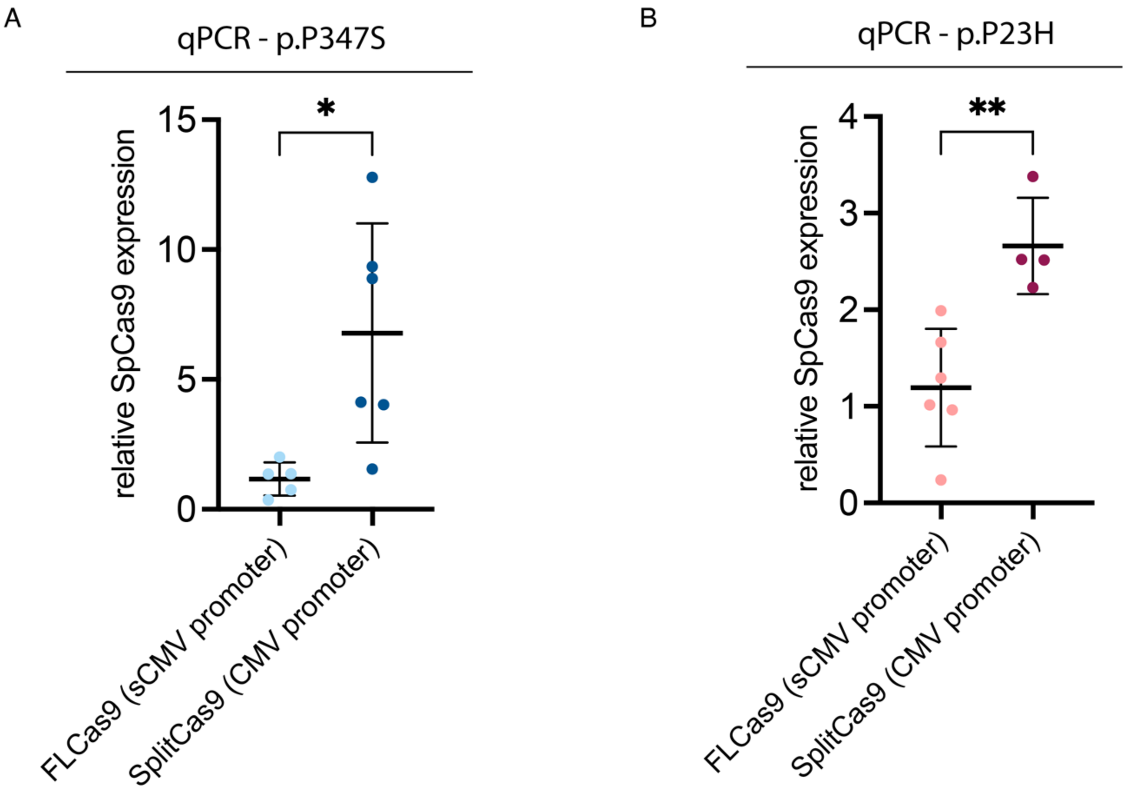


**Supplementary Figure 5. SpCas9 expression level in the photoreceptor using our two different AAV constructs. A and B**. RT-qPCR quantification of SpCas9 transcript levels at 3 weeks post-injection, normalized to *PDE6b* (expressed in the photoreceptors). Mean ± SD. In pP.P34S mice **(A)** or p.P23H mice **(B)**.
