## Supplementary methods for "CRISPR editing efficiency in RHO-associated retinitis pigmentosa depends on dual-AAV architecture and retinal degeneration"

| Targeted gene, sgRNA : | Spacer sequence (5’-3’) | PAM |
| --- | --- | --- |
| h*RHO* | CAGGACCACCAAGGACCACA | GGG |
| *mSag* | AGACATGAAGAACTGCCAGG | AGG |

**Supplementary table 1. sgRNA sequences used in this study.**

| Primer name | Experiment | Sequence (5’-3’) |
| --- | --- | --- |
| NGS-sgRNA RHO-Fw | Genomic DNA indels quantification | TGCTCAGTGCCATTACCTGGA |
| NGS-sgRNA RHO-Rev | Genomic DNA indels quantification | GAGTGCACCCTCCTTAGGC |
| NGS-sgRNA mSag-Fw | Genomic DNA indels quantification | GCTCTGTGCGGTTACTGATC |
| NGS-sgRNA mSag-Fw | Genomic DNA indels quantification | AGTGGAAATAAGCTGGTAATTTGCA |
| NGS-sgRNA RHO-mRNA-Fw | mRNA indels quantification | TTTGGAGGGCTTCTTTGCCA |
| NGS-sgRNA RHO-mRNA-Rev | mRNA indels quantification | TCGATTCCACACGAGCACTG |
| qPCR-hRHO-Fw | qPCR gene expression | TCATGGTCCTAGGTGGCTTC |
| qPCR-hRHO-Rev | qPCR gene expression | GGAAGTTGCTCATGGGCTTA |
| qPCR-Pde6b-Fw | qPCR gene expression | TCCGGGCCTATCTAAACTGC |
| qPCR-Pde6b-Rev | qPCR gene expression | AGAAGACAATTTCCCGGCCAT |
| qPCR-SpCas9-Fw | qPCR gene expression | |
| qPCR-SpCas9-Rev | qPCR gene expression | |

**Supplementary table 2. Primers used in this study.** gDNA: genomic DNA. sgRNA *hRHO* spacer sequence, NGS primers for *hRHO* and qPCR primers are from (Pulman et al. 2025). sgRNA *mSag* spacer sequence, *mSag* NGS primers are from (Pulman et al. 2024 Sept). *hRHO* qPCR primers are from (Botta et al. 2016).

### Supplementary Data 1. Annotated sequences of the dualAAV plasmids used in this study.

#### dualAAV-FLCas9 1 (ITR_sCMV_SpCas9_small-PolyA_ITR)

cctgcaggcagctgcgcgctcgctcgctcactgaggccgcccgggcaaagcccgggcgtcgggcgacctttggtcgcccggcctcag
tgagcgagcgagcgcgcagagagggagtggccaactccatcactaggggttcctatcgatggcgcgcctccagatatcatacactcg
agcaactttgtatagaaaagttgactcacggggatttccaagtctccaccccattgacgtcaatgggagtttgttttggcaccaaaatca
acgggactttccaaaatgtcgtaataaccccgccccgttgacgcaaatgggcggtaggcgtgtacggtgggaggtctatataagcag
agctcgtttagtgaaccgtcaagtttgtacaaaaaagcaggctgccaccatggactataaggaccacgacggagactacaaggatca
tgatattgattacaaagacgatgacgataagatggccccaaagaagaagcggaaggtcggtatccacggagtcccagcagccgaca
agaagtacagcatcggcctggacatcggcaccaactctgtgggctgggccgtgatcaccgacgagtacaaggtgcccagcaagaaa
ttcaaggtgctgggcaacaccgaccggcacagcatcaagaagaacctgatcggagccctgctgttcgacagcggcgaaacagccga
ggccacccggctgaagagaaccgccagaagaagatacaccagacggaagaaccggatctgctatctgcaagagatcttcagcaacg
agatggccaaggtggacgacagcttcttccacagactggaagagtccttcctggtggaagaggataagaagcacgagcggcacccc
atcttcggcaacatcgtggacgaggtggcctaccacgagaagtaccccaccatctaccacctgagaaagaaactggtggacagcacc
gacaaggccgacctgcggctgatctatctggccctggcccacatgatcaagttccggggccacttcctgatcgagggcgacctgaacc
ccgacaacagcgacgtggacaagctgttcatccagctggtgcagacctacaaccagctgttcgaggaaaaccccatcaacgccagcg

gcgtggacgccaaggccatcctgtctgccagactgagcaagagcagacggctggaaaatctgatcgcccagctgcccggcgagaag
aagaatggcctgttcggaaacctgattgccctgagcctgggcctgacccccaacttcaagagcaacttcgacctggccgaggatgcca
aactgcagctgagcaaggacacctacgacgacgacctggacaacctgctggcccagatcggcgaccagtacgccgacctgtttctgg
ccgccaagaacctgtccgacgccatcctgctgagcgacatcctgagagtgaacaccgagatcaccaaggcccccctgagcgcctctat
gatcaagagatacgacgagcaccaccaggacctgaccctgctgaaagctctcgtgcggcagcagctgcctgagaagtacaaagaga
ttttcttcgaccagagcaagaacggctacgccggctacattgacggcggagccagccaggaagagttctacaagttcatcaagcccat
cctggaaaagatggacggcaccgaggaactgctcgtgaagctgaacagagaggacctgctgcggaagcagcggaccttcgacaac
ggcagcatcccccaccagatccacctgggagagctgcacgccattctgcggcggcaggaagatttttacccattcctgaaggacaacc
gggaaaagatcgagaagatcctgaccttccgcatcccctactacgtgggccctctggccaggggaaacagcagattcgcctggatga
ccagaaagagcgaggaaaccatcaccccctggaacttcgaggaagtggtggacaagggcgcttccgcccagagcttcatcgagcgg
atgaccaacttcgataagaacctgcccaacgagaaggtgctgcccaagcacagcctgctgtacgagtacttcaccgtgtataacgagc
tgaccaaagtgaaatacgtgaccgagggaatgagaaagcccgccttcctgagcggcgagcagaaaaaggccatcgtggacctgctg
ttcaagaccaaccggaaagtgaccgtgaagcagctgaaagaggactacttcaagaaaatcgagtgcttcgactccgtggaaatctcc
ggcgtggaagatcggttcaacgcctccctgggcacataccacgatctgctgaaaattatcaaggacaaggacttcctggacaatgag
gaaaacgaggacattctggaagatatcgtgctgaccctgacactgtttgaggacagagagatgatcgaggaacggctgaaaacctat
gcccacctgttcgacgacaaagtgatgaagcagctgaagcggcggagatacaccggctggggcaggctgagccggaagctgatcaa
cggcatccgggacaagcagtccggcaagacaatcctggatttcctgaagtccgacggcttcgccaacagaaacttcatgcagctgatc
cacgacgacagcctgacctttaaagaggacatccagaaagcccaggtgtccggccagggcgatagcctgcacgagcacattgccaa
tctggccggcagccccgccattaagaagggcatcctgcagacagtgaaggtggtggacgagctcgtgaaagtgatgggccggcaca
agcccgagaacatcgtgatcgaaatggccagagagaaccagaccacccagaagggacagaagaacagccgcgagagaatgaagc
ggatcgaagagggcatcaaagagctgggcagccagatcctgaaagaacaccccgtggaaaacacccagctgcagaacgagaagct
gtacctgtactacctgcagaatgggcgggatatgtacgtggaccaggaactggacatcaaccggctgtccgactacgatgtggaccat
atcgtgcctcagagctttctgaaggacgactccatcgacaacaaggtgctgaccagaagcgacaagaaccggggcaagagcgacaa
cgtgccctccgaagaggtcgtgaagaagatgaagaactactggcggcagctgctgaacgccaagctgattacccagagaaagttcga
caatctgaccaaggccgagagaggcggcctgagcgaactggataaggccggcttcatcaagagacagctggtggaaacccggcag
atcacaaagcacgtggcacagatcctggactcccggatgaacactaagtacgacgagaatgacaagctgatccgggaagtgaaagt
gatcaccctgaagtccaagctggtgtccgatttccggaaggatttccagttttacaaagtgcgcgagatcaacaactaccaccacgccc
acgacgcctacctgaacgccgtcgtgggaaccgccctgatcaaaaagtaccctaagctggaaagcgagttcgtgtacggcgactaca
aggtgtacgacgtgcggaagatgatcgccaagagcgagcaggaaatcggcaaggctaccgccaagtacttcttctacagcaacatca
tgaactttttcaagaccgagattaccctggccaacggcgagatccggaagcggcctctgatcgagacaaacggcgaaaccggggag
atcgtgtgggataagggccgggattttgccaccgtgcggaaagtgctgagcatgccccaagtgaatatcgtgaaaaagaccgaggtg
cagacaggcggcttcagcaaagagtctatcctgcccaagaggaacagcgataagctgatcgccagaaagaaggactgggaccctaa
gaagtacggcggcttcgacagccccaccgtggcctattctgtgctggtggtggccaaagtggaaaagggcaagtccaagaaactgaa
gagtgtgaaagagctgctggggatcaccatcatggaaagaagcagcttcgagaagaatcccatcgactttctggaagccaagggcta
caaagaagtgaaaaaggacctgatcatcaagctgcctaagtactccctgttcgagctggaaaacggccggaagagaatgctggcctc
tgccggcgaactgcagaagggaaacgaactggccctgccctccaaatatgtgaacttcctgtacctggccagccactatgagaagct
gaagggctcccccgaggataatgagcagaaacagctgtttgtggaacagcacaagcactacctggacgagatcatcgagcagatca
gcgagttctccaagagagtgatcctggccgacgctaatctggacaaagtgctgtccgcctacaacaagcaccgggataagcccatca
gagagcaggccgagaatatcatccacctgtttaccctgaccaatctgggagcccctgccgccttcaagtactttgacaccaccatcgac
cggaagaggtacaccagcaccaaagaggtgctggacgccaccctgatccaccagagcatcaccggcctgtacgagacacggatcga
cctgtctcagctgggaggcgacaaaaggccggcggccacgaaaaaggccggccaggcaaaaaagaaaaagtaaaataaaagatc
tttattttcattagatctgtgtgttggttttttgtgtgacccagctttcttgtacaaagtggtgatggccggccgcttcgagttaattaatcca
accggttaccgcctaggatcgatagatctaggaacccctagtgatggagttggccactccctctctgcgcgctcgctcgctcactgagg
ccgggcgaccaaaggtcgcccgacgcccgggctttgcccgggcggcctcagtgagcgagcgagcgcgcagctgcctgcagg

### dualAAV-FLCas9 1 (ITR_u6_sgRNA h*RHO* (*For mSag ; see Supplementary table 1*)_CAG_EGFP_BHG pA_ITR)

ctgcgcgctcgctcgctcactgaggccgcccgggcaaagcccgggcgtcgggcgacctttggtcgcccggcctcagtgagcgagcga
gcgcgcagagagggagtggccaactccatcactaggggttccttctagacaactttgtatagaaaagttggagggcctatttcccatga
ttccttcatatttgcatatacgatacaaggctgttagagagataattggaattaatttgactgtaaacacaaagatattagtacaaaata
cgtgacgtagaaagtaataatttcttgggtagtttgcagttttaaaattatgttttaaaatggactatcatatgcttaccgtaacttgaaag
tatttcgatttcttggctttatatatcttgtggaaaggacgaaacaccgcaggaccaccaaggaccacagttttagagctagaaatagca
agttaaaataaggctagtccgttatcaacttgaaaaagtggcaccgagtcggtgcttttttgtctagaggtacccaagtttgtacaaaaa
agcaggctgtcgacattgattattgactagttattaatagtaatcaattacggggtcattagttcatagcccatatatggagttccgcgtta
cataacttacggtaaatggcccgcctggctgaccgcccaacgacccccgcccattgacgtcaataatgacgtatgttcccatagtaacg
ccaatagggactttccattgacgtcaatgggtggagtatttacggtaaactgcccacttggcagtacatcaagtgtatcatatgccaagt
acgccccctattgacgtcaatgacggtaaatggcccgcctggcattatgcccagtacatgaccttatgggactttcctacttggcagtac
atctacgtattagtcatcgctattaccatggtcgaggtgagccccacgttctgcttcactctccccatctcccccccctccccacccccaat
tttgtatttatttattttttaattattttgtgcagcgatgggggcggggggggggggggggcgcgcgccaggcggggcggggcggggcg
aggggcggggcggggcgaggcggagaggtgcggcggcagccaatcagagcggcgcgctccgaaagtttccttttatggcgaggcg
gcggcggcggcggccctataaaaagcgaagcgcgcggcgggcgggagtcgctgcgcgctgccttcgccccgtgccccgctccgccg
ccgcctcgcgccgcccgccccggctctgactgaccgcgttactcccacaggtgagcgggcgggacggcccttctcctccgggctgtaa
ttagcgcttggtttaatgacggcttgtttcttttctgtggctgcgtgaaagccttgaggggctccgggagggccctttgtgcggggggagc
ggctcggggggtgcgtgcgtgtgtgtgtgcgtggggagcgccgcgtgcggctccgcgctgcccggcggctgtgagcgctgcgggcgc
ggcgcggggctttgtgcgctccgcagtgtgcgcgaggggagcgcggccgggggcggtgccccgcggtgcggggggggctgcgagg
ggaacaaaggctgcgtgcggggtgtgtgcgtgggggggtgagcagggggtgtgggcgcgtcggtcgggctgcaaccccccctgcac
ccccctccccgagttgctgagcacggcccggcttcgggtgcggggctccgtacggggcgtggcgcggggctcgccgtgccgggcggg
gggtggcggcaggtgggggtgccgggcggggcggggccgcctcgggccggggagggctcgggggaggggcgcggcggcccccg
gagcgccggcggctgtcgaggcgcggcgagccgcagccattgccttttatggtaatcgtgcgagagggcgcagggacttcctttgtcc
caaatctgtgcggagccgaaatctgggaggcgccgccgcaccccctctagcgggcgcggggcgaagcggtgcggcgccggcagga
aggaaatgggcggggagggccttcgtgcgtcgccgcgccgccgtccccttctccctctccagcctcggggctgtccgcggggggacg
gctgccttcgggggggacggggcagggcggggttcggcttctggcgtgtgaccggcggctctagagcctctgctaaccatgttcatgc
cttcttctttttcctacagctcctgggcaacgtgctggttattgtgctgtctcatcattttggcaaagaattcacccagctttcttgtacaaag
tgggccaccatggtgagcaagggcgaggagctgttcaccggggtggtgcccatcctggtcgagctggacggcgacgtaaacggcca
caagttcagcgtgtccggcgagggcgagggcgatgccacctacggcaagctgaccctgaagttcatctgcaccaccggcaagctgcc
cgtgccctggcccaccctcgtgaccaccctgacctacggcgtgcagtgcttcagccgctaccccgaccacatgaagcagcacgacttct
tcaagtccgccatgcccgaaggctacgtccaggagcgcaccatcttcttcaaggacgacggcaactacaagacccgcgccgaggtga
agttcgagggcgacaccctggtgaaccgcatcgagctgaagggcatcgacttcaaggaggacggcaacatcctggggcacaagctg
gagtacaactacaacagccacaacgtctatatcatggccgacaagcagaagaacggcatcaaggtgaacttcaagatccgccacaa
catcgaggacggcagcgtgcagctcgccgaccactaccagcagaacacccccatcggcgacggccccgtgctgctgcccgacaacc
actacctgagcacccagtccgccctgagcaaagaccccaacgagaagcgcgatcacatggtcctgctggagttcgtgaccgccgccg
ggatcactctcggcatggacgagctgtacaagtaacaactttattatacatagttggaattcctagagctcgctgatcagcctcgactgt
gccttctagttgccagccatctgttgtttgcccctcccccgtgccttccttgaccctggaaggtgccactcccactgtcctttcctaataaa
atgaggaaattgcatcgcattgtctgagtaggtgtcattctattctggggggtggggtggggcaggacagcaagggggaggattggg
aagagaatagcaggcatgctggggagggccgcaggaacccctagtgatggagttggccactccctctctgcgcgctcgctcgctcact
gaggccgggcgaccaaaggtcgcccgacgcccgggctttgcccgggcggcctcagtgagcgagcgagcgcgcag

### dualAAV-SplitCas9 1 (ITR_u6_sgRNA hRHO_CMV_SpCas9 N-term_BHG polyA_ITR)

ctgcgcgctcgctcgctcactgaggccgcccgggcaaagcccgggcgtcgggcgacctttggtcgcccggcctcagtgagcgagcga
gcgcgcagagagggagtggccaactccatcactaggggttccttctagacaactttgtatagaaaagttggagggcctatttcccatga
ttccttcatatttgcatatacgatacaaggctgttagagagataattggaattaatttgactgtaaacacaaagatattagtacaaaata

cgtgacgtagaaagtaataatttcttgggtagtttgcagttttaaaattatgttttaaaatggactatcatatgcttaccgtaacttgaaag
tatttcgatttcttggctttatatatcttgtggaaaggacgaaacaccgcaggaccaccaaggaccacagttttagagctagaaatagca
agttaaaataaggctagtccgttatcaacttgaaaaagtggcaccgagtcggtgcttttttgtctagaggtacccaagtttgtacaaaaa
agcaggcttagttattaatagtaatcaattacggggtcattagttcatagcccatatatggagttccgcgttacataacttacggtaaatg
gcccgcctggctgaccgcccaacgacccccgcccattgacgtcaataatgacgtatgttcccatagtaacgccaatagggactttccat
tgacgtcaatgggtggagtatttacggtaaactgcccacttggcagtacatcaagtgtatcatatgccaagtacgccccctattgacgtc
aatgacggtaaatggcccgcctggcattatgcccagtacatgaccttatgggactttcctacttggcagtacatctacgtattagtcatcg
ctattaccatggtgatgcggttttggcagtacatcaatgggcgtggatagcggtttgactcacggggatttccaagtctccaccccattg
acgtcaatgggagtttgttttggcaccaaaatcaacgggactttccaaaatgtcgtaacaactccgccccattgacgcaaatgggcggt
aggcgtgtacggtgggaggtctatataagcagagctggtttagtgaaccgtcagatcacccagctttcttgtacaaagtgggccaccat
ggaaggcgccgataagcggaccgccgacggcagcgagttcgagagccctaagaaaaagaggaaggtgggtatccacggagtccca
gcagccgacaagaagtattctatcggactggatatcggcaccaactctgttggatgggccgtgatcaccgacgagtacaaggtgccca
gcaagaaattcaaggtgctgggcaacaccgacaggcacagcatcaagaagaacctgatcggcgcactgctgttcgactctggcgaa
acagccgaggccaccagactgaagagaacagcccgcagacggtacaccagaagaaagaaccggatctgctacctccaagagatct
tcagcaacgagatggccaaggtggacgacagcttcttccacagactggaagagtccttcctggtggaagaggacaagaagcacgag
agacaccccatcttcggcaacatcgtggacgaggtggcctaccacgagaagtaccccaccatctaccacctgagaaagaaactggtg
gacagcaccgacaaggccgacctgagactgatctatctggccctggctcacatgatcaagttccggggccacttcctgatcgagggcg
acctgaatcctgacaacagcgacgtggacaagctgttcatccagctggtgcagacctacaaccagctgttcgaggaaaaccccatca
acgccagcggagtggatgccaaggccatcctgtctgccagactgagcaagagcagacggctggaaaatctgatcgcccagctgcctg
gcgagaagaagaatggcctgttcggcaacctgattgccctgagcctgggcctgacacctaacttcaagagcaacttcgacctggccga
ggacgccaaactgcagctgagcaaggacacctacgacgacgacctggacaatctgctggcccagatcggcgatcagtacgccgactt
gtttctggccgccaagaatctgagcgacgccatcctgctgtccgacatcctgagagtgaactgcctgagctacgataccgagatcctga
ccgtggaatacggcttcctgcctatcggcaagatcgtcgaggaacggatcgagtgcacagtgtacaccgtggataagaatggcttcgt
gtacacccagcctatcgctcagtggcacaacagaggcgagcaagaggtgttcgagtactgcctggaagatggcagcatcatccgggc
caccaaggaccacaagtttatgaccaccgacggccagatgctgcccatcgacgagatctttgagagaggcctggacctgaaacaggt
ggacggactgcctagcggcggatctgaaggcgctgataaaagaaccgccgatggctccgagttcgagagccctaagaaaaagcgg
aaggtgtgacaactttattatacatagttggaattcctagagctcgctgatcagcctcgactgtgccttctagttgccagccatctgttgtt
tgcccctcccccgtgccttccttgaccctggaaggtgccactcccactgtcctttcctaataaaatgaggaaattgcatcgcattgtctga
gtaggtgtcattctattctggggggtggggtggggcaggacagcaagggggaggattgggaagagaatagcaggcatgctggggag
ggccgcaggaacccctagtgatggagttggccactccctctctgcgcgctcgctcgctcactgaggccgggcgaccaaaggtcgcccg
acgcccgggctttgcccgggcggcctcagtgagcgagcgagcgcgcag

### dualAAV-SplitCas9 2 (ITR_CMV_SpCas9 C-term_BHG polyA_ITR)

ctgcgcgctcgctcgctcactgaggccgcccgggcaaagcccgggcgtcgggcgacctttggtcgcccggcctcagtgagcgagcga
gcgcgcagagagggagtggccaactccatcactaggggttccttctagacaactttgtatagaaaagttgtagttattaatagtaatca
attacggggtcattagttcatagcccatatatggagttccgcgttacataacttacggtaaatggcccgcctggctgaccgcccaacgac
ccccgcccattgacgtcaataatgacgtatgttcccatagtaacgccaatagggactttccattgacgtcaatgggtggagtatttacgg
taaactgcccacttggcagtacatcaagtgtatcatatgccaagtacgccccctattgacgtcaatgacggtaaatggcccgcctggca
ttatgcccagtacatgaccttatgggactttcctacttggcagtacatctacgtattagtcatcgctattaccatggtgatgcggttttggc
agtacatcaatgggcgtggatagcggtttgactcacggggatttccaagtctccaccccattgacgtcaatgggagtttgttttggcacc
aaaatcaacgggactttccaaaatgtcgtaacaactccgccccattgacgcaaatgggcggtaggcgtgtacggtgggaggtctatat
aagcagagctggtttagtgaaccgtcagatccaagtttgtacaaaaaagcaggctgccaccatggaaggagctgataagcggacag
ccgacggcagcgagttcgagagccctaagaagaaaagaaaggtgtccggcggatctgtcaagatcatcagcagaaagagcctggg
cacccagaacgtgtacgatatcggagtgggcgagccccacaactttctgctcaagaatggcctggtggccagcaactgcgagatcac
caaggcacctctgagcgcctctatgatcaagagatacgacgagcaccaccaggatctgaccctgctgaaggccctcgttagacagca

gctgccagagaagtacaaagagattttcttcgaccagagcaagaacggctacgccggctacattgatggcggagccagccaagagg
aattctacaagttcatcaagcccatcctcgagaagatggacggcaccgaggaactgctggtcaagctgaacagagaggacctgctga
gaaagcagagaaccttcgacaacggcagcatccctcaccagatccacctgggagaactgcacgccattctgcggagacaagaggac
ttttacccattcctgaaggacaaccgggaaaagatcgagaaaatcctgaccttcaggatcccctactacgtgggaccactggccagag
gcaatagcagattcgcctggatgaccagaaagagcgaggaaaccatcactccctggaacttcgaggaagtggtggacaagggcgcc
agcgctcagtccttcatcgagcggatgaccaacttcgataagaacctgcctaacgagaaggtgctgcccaagcacagcctgctgtacg
agtacttcaccgtgtacaacgagctgaccaaagtgaaatacgtgaccgagggaatgagaaagcccgcctttctgagcggcgagcaga
aaaaggccatcgtggatctgctgttcaagaccaaccggaaagtgaccgtgaagcagctgaaagaggactacttcaagaaaatcgag
tgcttcgacagcgtcgagatctccggcgtggaagatcggttcaatgccagcctgggcacataccacgatctgctgaaaattatcaagg
acaaggacttcctggacaacgaagagaacgaggacatccttgaggacatcgtgctgacactgaccctgtttgaggacagagagatga
tcgaggaacggctgaaaacatacgcccacctgttcgacgacaaagtgatgaagcaactgaagcggcggagatacaccggctgggg
cagactgtctcggaagctgatcaacggcatccgggataagcagtccggcaagaccatcctggactttctgaagtccgacggcttcgcc
aacagaaacttcatgcagctgattcacgacgacagcctcaccttcaaagaggatatccagaaagcccaggtgtccggccagggcgat
tctctgcatgagcacattgccaacctggccggctctcccgccattaagaaaggcatcctgcagacagtgaaggtggtggacgagcttg
tgaaagtgatgggcagacacaagcccgagaacatcgtgatcgaaatggccagagagaaccagaccacacagaagggacagaaga
acagccgcgagagaatgaagcggatcgaagagggcatcaaagagctgggcagccagatcctgaaagaacaccccgtggaaaaca
cccagctgcagaacgagaagctgtacctgtactacctgcagaatggacgggatatgtacgtggaccaagagctggacatcaacaga
ctgtccgactacgatgtggaccatatcgtgccccagtcttttctgaaggacgactccatcgacaacaaggtcctgaccagatccgacaa
gaatcggggcaagagcgacaacgtgccctccgaagaggtggtcaagaagatgaagaactactggcgacagctgctgaacgccaag
ctgattacccagcggaagttcgacaatctgaccaaggccgaaagaggcggcctgagcgaactggataaggccggcttcatcaagag
acagctggtggaaacccggcagatcacaaagcacgtggcacagattctggactctcggatgaacactaagtacgacgagaacgaca
aactgatccgcgaagtgaaagtcatcaccctgaagtccaagctggtgtccgatttccggaaggatttccagttctacaaagtgcgcgag
atcaacaactaccatcacgcccacgacgcctacctgaatgccgttgttggaacagccctgatcaaaaagtaccctaagctggaaagc
gagttcgtgtacggcgactacaaggtgtacgacgtgcggaagatgatcgccaagagcgagcaagagattggcaaggcaaccgccaa
gtacttcttctacagcaacatcatgaactttttcaagacagagatcaccctcgccaacggcgagatcagaaagcggcctctgatcgaga
caaacggcgaaaccggcgagattgtgtgggataagggcagagactttgccacagtgcggaaagtgctgagcatgccccaagtgaat
atcgtgaagaaaaccgaggtgcagacaggcggcttcagcaaagagtctatcctgcctaagcggaactccgacaagctgatcgccag
aaagaaggactgggaccccaagaagtacggcggcttcgattctcctaccgtggcctatagcgtgctggtggtggccaaagtggaaaa
gggcaagtccaagaaactcaagagcgtgaaagagctgctggggatcaccatcatggaaagaagcagcttcgagaagaatccgatcg
atttcctcgaggccaagggctacaaagaagtgaaaaaggacctgatcatcaagctccccaagtactccctgttcgagctggaaaacg
gccggaagagaatgctggcctctgctggcgaactgcagaagggaaacgaactggccctgcctagcaaatatgtgaacttcctgtacc
tggccagccactatgagaagctgaagggcagccccgaggacaatgagcaaaagcagctgtttgtggaacagcacaagcactacctg
gacgagatcatcgagcagatcagcgagtttagcaagagagtgattctggccgacgccaatctggacaaagtgctgtccgcctacaac
aagcaccgggacaagcctatcagagagcaggccgagaatatcatccacctgtttaccctgaccaacctgggagcccctgccgccttc
aagtactttgacaccaccatcgaccggaagcggtacacctccaccaaagaggtgctggacgccactctgatccaccagtctatcaccg
gcctgtacgagacacggatcgacctgtctcaactcggaggcgacgaaggcgccgataagagaaccgccgatggctctgagttcgaga
gccccaagaaaaagcgcaaagtgtgaacccagctttcttgtacaaagtgggaattcctagagctcgctgatcagcctcgactgtgcctt
ctagttgccagccatctgttgtttgcccctcccccgtgccttccttgaccctggaaggtgccactcccactgtcctttcctaataaaatgag
gaaattgcatcgcattgtctgagtaggtgtcattctattctggggggtggggtggggcaggacagcaagggggaggattgggaagag
aatagcaggcatgctggggagggccgcaggaacccctagtgatggagttggccactccctctctgcgcgctcgctcgctcactgaggc
cgggcgaccaaaggtcgcccgacgcccgggctttgcccgggcggcctcagtgagcgagcgagcgcgcag

### References


Botta S et al. 2016. Rhodopsin targeted transcriptional silencing by DNA-binding. eLife. 5:e12242. https://doi.org/10.7554/eLife.12242

Pulman J et al. 2024. Direct delivery of Cas9 or base editor protein and guide RNA complex enables genome editing in the retina. Molecular Therapy - Nucleic Acids. 102349. https://doi.org/10.1016/j.omtn.2024.102349

Pulman J et al. 2025. Retinal organoids mirror CRISPR-Cas9 gene editing efficiency observed in vivo. Molecular Therapy Methods & Clinical Development. 33(4):101627. https://doi.org/10.1016/j.omtm.2025.101627
